# On the Approximation Ratio of the Neighbor-Joining Algorithm

**DOI:** 10.64898/2026.11.30.770118

**Authors:** Daniele Catanzaro, Raffaele Pesenti, Francesco Pisanu

**Affiliations:** Center for Operations Research and Econometrics, Université Catholique de Louvain, Louvain-la-Neuve, Belgium; Venice School of Management, Ca’ Foscari University of Venice, Venice, Italy

**Keywords:** Neighbor-Joining, balanced minimum evolution, approximation ratio, phylogenetics

## Abstract

**Motivation:** Nearly four decades after the introduction of the *Neighbor-Joining* (NJ) algorithm quantifying how close its phylogeny is to the optimum of the *Balanced Minimum Evolution Problem* (BMEP) on a given dissimilarity matrix remains an open problem.

**Results:** We close this gap with computable, instance-specific certificates of the NJ approximation ratio, without solving the BMEP to optimality. We combine a hierarchy of lower bounds, including a new quartet-based peeling bound, with a certificate based on additive fitting error. We prove that the excess BME length of any phylogeny is at most *n* times its additive fitting error, and derive a sufficient condition for exact BME optimality. On nine biological benchmarks with 12 to 500 taxa, a row-wise bound computable in *O*(*n*^2^ log *n*) time certifies an excess of at most 43.7%. Peeling improves this bound on eight of the nine datasets; the best available bounds certify approximation ratios from 1.002 to 1.409.

**Availability and Implementation:** Code and data are available at https://doi.org/10.71731/DATA_UNIVE/163YOI.

## 1 Introduction

The *Neighbor-Joining* (NJ) algorithm, introduced by Saitou and Nei almost four decades ago [1], remains one of the most widely used distance-based methods in molecular phylogenetics [2]. For a set of *n ≥* 3 species (or *taxa*), pairwise *evolutionary distances* are collected in an *n × n dissimilarity matrix* **D**. Taking **D** as input, NJ reconstructs an *Unrooted Binary Tree* (UBT) whose leaves are the taxa, in *O*(*n*^3^) time [3, 2]. NJ is also interpreted as a greedy heuristic for the *Balanced Minimum Evolution Problem* (BMEP), since its selection criterion minimizes at each iteration the tree length estimated under the *Balanced Minimum Evolution* (BME) criterion [4].

Let [*n*] = {1, …, *n}* denote the set of taxa under study and let *U* _*n*_ denote the set of UBTs with leaf set [*n*]. For every *T ∈ U* _*n*_ and every pair of distinct taxa *i, j* ∈[*n*], let *τ*_*ij*_(*T*) denote the *path-length* between *i* and *j* in *T*, i.e., the number of edges on the unique path connecting *i* to *j* in *T*. The *dissimilarity matrix* **D** = (*d*_*ij*_)_*i,j∈*[*n*]_ is symmetric, with zero diagonal and nonnegative off-diagonal entries. The *BME length* of a phylogeny *T ∈ U*_*n*_ is then defined as [4]:

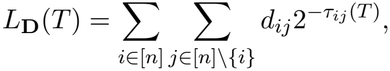

and the BMEP consists in finding a phylogeny 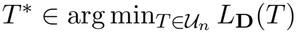.

For a given dissimilarity matrix with positive BME optimum, the *approximation ratio* of the phylogeny *T*_NJ_ returned by NJ is 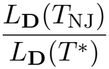. Previous studies identify regions of the space of dissimilarity matrices in which NJ is BME-optimal [5, 6], but do not bound its suboptimality outside these regions. The BMEP is *NP*-hard, and there exists a constant *c >* 1 such that, unless *P* = *NP*, no polynomial-time algorithm can approximate it within a factor *c*^*n*^ [7, Theorem 3.1]. Even optimizing a linear function of the path-lengths is strongly *NP*-hard [8]. The guarantees available specifically for NJ concern topological robustness, including its *safety radius* 1/2 [9] and its robustness as a quartet method [10]. The BME criterion has the same safety radius [11], but these results do not generally quantify NJ’s approximation ratio outside the corresponding conditions.

In this article, we close this gap by developing computable, instance-specific upper bounds on the approximation ratio achieved by NJ, without solving the BMEP to optimality. Any positive lower bound LB(**D**) on *L*_**D**_(*T*\*) yields

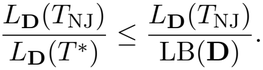

We refer to the right-hand side as the *direct ratio certificate*: its strength and computational cost depend on the lower bound.

The contributions of this article are threefold. First, we develop a hierarchy of lower bounds on *L*_**D**_(*T*\*) that trades certificate strength for computational cost: a *k-based bound*, computable in *O*(*n*^2^) time, a *row-wise bound*, computable in *O*(*n*^2^ log *n*) time, and a new *quartet-based peeling bound*. Peeling exploits quartet consistency [10, 12] to extract nonnegative components with certified BME minima, then bounds the residual through the row-wise bound. Each bound is never weaker than the preceding one. We complement this hierarchy with a *Linear Programming* (LP) relaxation of the BMEP [13].

Second, we prove that the BME length of any UBT *T* exceeds *L*_**D**_(*T*\*) by at most *nε*_*T*_, where *ε*_*T*_ is the *additive fitting error* of **D** on *T*, computed over nonnegative edge weights. Combined with any positive lower bound on the BME optimum, this yields a *fit-based ratio certificate*.

Third, by relating the additive fitting error of *T*_NJ_ to the safety radius of the BME criterion [11], we derive a sufficient condition for its *exact BME optimality*, checkable by solving a single LP.

We evaluate these certificates on nine biological benchmark datasets with 12 to 500 taxa. The row-wise bound certifies that the BME length of the NJ phylogeny exceeds the optimum by at most 43.7%. Peeling improves this bound on eight of the nine datasets; the best available bounds yield certified approximation ratios from 1.002 to 1.409. Although we focus on NJ, all certificates apply to phylogenies returned by other BMEP heuristics, including those implemented in FastME [14].

In Section 2, we define and prove the validity of the certificates, derive the sufficient optimality condition, study their interpretation and sensitivity to additive liftings, and develop the lower bounds with their computational cost. Section 3 reports the numerical experiments, and Section 4 draws the conclusions.

## 2 Computable certificates and lower bounds

In this section, we prove that the fit-based ratio certificate is an upper bound on the approximation ratio of NJ, we derive a sufficient condition for the exact BME optimality of *T*_NJ_, and we discuss the interpretation of the two certificates and their sensitivity to additive liftings of **D**.

### 2.1 Fitting and ratio certificates

A dissimilarity matrix **D** is *additive* if there exists a UBT *T ∈ U*_*n*_ and nonnegative edge weights *w* = (*w*_*e*_)_*e ∈ E*(*T*)_ such that 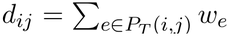 for all distinct *i, j ∈* [*n*], where *E*(*T*) denotes the edge set of *T* and *P*_*T*_ (*i, j*) the set of edges on the unique path connecting *i* to *j* in *T*. When *T* and *w* are given, we denote the corresponding additive matrix by **D**(*T, w*). We also recall that every *T ∈ U*_*n*_ satisfies *Kraft’s equality* [13], i.e., 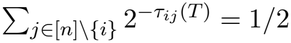 for every *i ∈* [*n*], which implies 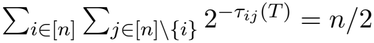.

Given two dissimilarity matrices **D** and **D**′ of the same order, we write 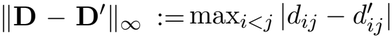. We define the *additive fitting error* of **D** on a UBT *T ∈ U*_*n*_ as

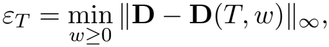

and we write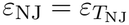. Observe that *ε*_*T*_ = 0 if and only if **D** admits an additive representation on *T*. The value *ε*_NJ_ can be computed by solving the following *fitting LP*:

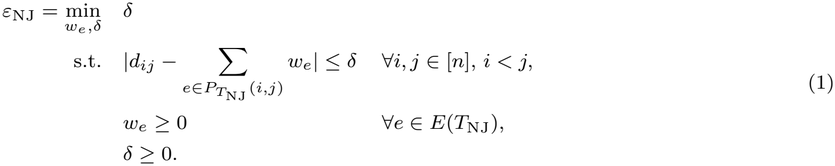

This LP has 2*n* − 3 edge-weight variables, one deviation variable, and two linear inequalities for each of the 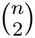 unordered pairs of taxa, and can therefore be solved in polynomial time.

Finally, given a lower bound LB(**D**) on *L*_**D**_(*T*\*), with LB(**D**) *>* 0, we recall that *L*_**D**_(*T*_NJ_)/ LB(**D**) provides an upper bound on the approximation ratio of NJ on **D**, which we call the *direct ratio certificate*. We further define 1 + *nε*_NJ_/ LB(**D**) as the *fit-based ratio certificate*. Both certificates are computed a posteriori, after running NJ on **D**: the former only requires a lower bound, whereas the latter also requires solving (1). In Section 2.2, we prove that the fit-based ratio certificate also provides an upper bound on the approximation ratio of NJ on **D**.

### 2.2 Validity and exact optimality

#### Lemma 1.

*For any symmetric matrices* **D, D**′ *with zero diagonal and any T ∈ U*_*n*_,

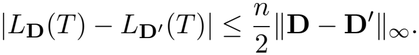

*Proof*. The BME coefficients are nonnegative. Bounding each difference by ∥**D**− **D**′∥_∞_ and using Kraft’s equality gives

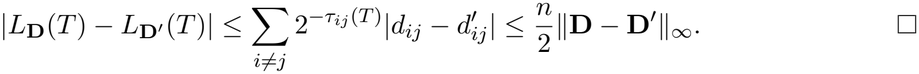

The additive matrices **D**(*T, w*) with *w*_*e*_ *≥* 0 has the *additive optimality property*: the phylogeny *T* is BME-optimal for **D**(*T, w*) (see, e.g., [15]). If some internal edge weights vanish, other phylogenies in *U*_*n*_ may attain the same BME value.

#### Theorem 1.

*For every dissimilarity matrix* **D** *and every T ∈ U*_*n*_,

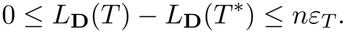

*Proof*. Let *w*\**≥* 0 attain the minimum defining *ε*_*T*_. By additive optimality,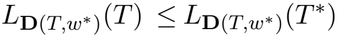. Applying Lemma 1 with **D**′ = **D**(*T, w*\*) to *T* and *T*\* bounds each change in BME length by *nε*_*T*_ /2. Together with the fitted comparison, this gives *L*_**D**_(*T*) *− L*_**D**_(*T*\*) *≤ nε*_*T*_. The lower bound follows from the optimality of *T*\*.

Theorem 1 immediately yields the validity of the fit-based ratio certificate.

#### Corollary 1.

*If* 0 *<* LB(**D**) *≤ L*_**D**_(*T*\*), *then*

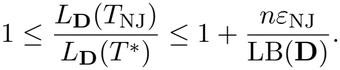

The value of *ε*_NJ_ can also be interpreted in terms of the safety radius of the BME criterion. Let *w*\* be any optimal solution of (1) and let *E*^*°*^(*T*_NJ_) denote the set of internal edges of *T*_NJ_ (with min ∅ = +*∞* for *n* = 3).

#### Theorem 2.

*If*

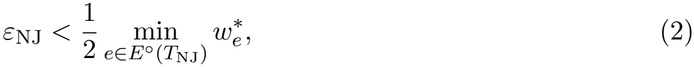

*then T*_NJ_ *is the unique BME-optimal phylogeny*.

*Proof*. Let *M >* 2*ε*_NJ_ and let *A* be the matrix with *A*_*ij*_ = 2*M* for *i ≠j* and *A*_*ii*_ = 0. Then **D**(*T*_NJ_, *w*\*)+*A* is the additive matrix supported by *T*_NJ_ whose pendant edge weights are increased by *M*; its internal edge weights exceed 2*ε*_NJ_ by (2) and its pendant edge weights are at least *M >* 2*ε*_NJ_, so that all its edge weights exceed 2*ε*_NJ_ = 2 ∥ (**D** + *A*) − (**D**(*T*_NJ_, *w*\*) + *A*) ∥_∞_. Hence, by the safety-radius theorem for the BME criterion [11, Theorems 5 and 10], *T*_NJ_ is the unique BME-optimal phylogeny for **D** + *A*, and therefore for **D**, since Kraft’s equality gives *L*_**D**+*A*_(*T*) = *L*_**D**_(*T*) + *nM* for every *T ∈ U*_*n*_.

Unlike the fit-based ratio certificate, condition (2) certifies that *T*_NJ_ is exactly BME-optimal, independently of any lower bound, and its failure does not imply that *T*_NJ_ is suboptimal. Restricting (2) to internal edges is essential: since every path between two taxa contains at least two edges, a condition involving all edges would require every off-diagonal entry of **D** to exceed 3*ε*_NJ_, which fails on all the instances of Section 3.

### 2.3 Interpretation and sensitivity

The direct ratio certificate bounds the approximation ratio of NJ by replacing the unknown BME optimum with a lower bound; however, a small direct ratio alone does not establish that **D** is close to an additive matrix supported by *T*_NJ_. The fit-based ratio certificate, instead, depends on the distance *ε*_NJ_ from **D** to these additive matrices, measured relative to a certified BME scale, and its value therefore reflects both the fitting error and the tightness of the lower bound.

To make the normalization explicit, let *d*_min_ := min_*i<j*_ *d*_*ij*_. If *d*_min_ *>* 0, Kraft’s equality gives *L*_**D**_(*T*\*) *≥ nd*_min_/2 and hence

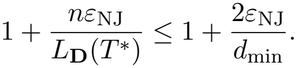

The right-hand side of the preceding inequality is the fit-based certificate obtained with the lower bound *nd*_min_/2, which the row-wise and peeling bounds of Section 2.4 never undercut. Thus *ε*_NJ_*/d*_min_ *≪* 1 ensures a fit-based certificate close to 1 even when the lower bound is not tight, certifying near-optimal BME quality. The safety-radius threshold 1/2 in (2) scales the shortest fitted internal edge. Within that radius, *T*_NJ_ is BME-optimal, although the fit-based certificate exceeds 1 whenever the fitting error is positive, and the more so the less tight the lower bound. A fit-based ratio certificate close to 1 does not by itself establish (2) or exact BME optimality.

The normalization also makes the comparison independent of distance units: multiplying **D** and its chosen lower bound by the same positive factor multiplies *ε*_NJ_ equally, leaving the ratio certificate unchanged.

#### Sensitivity to additive liftings

The numerical value of a ratio certificate can be sensitive to transformations of the dissimilarity matrix **D** that leave the relevant phylogenies unchanged. Consider the nonnegative star-tree metric *A* defined by *A*_*ij*_ = *w*_*i*_ +*w* _*j*_ for *i ≠ j* and *A*_*ii*_ = 0, and call **D** + *A* an *additive lifting* of **D**. Kraft’s equality gives *L*_*A*_(*T*) = ∑_*i*_ *w*_*i*_ for every phylogeny *T*, and hence

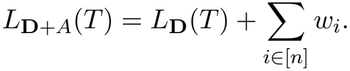

Adding *A* therefore leaves the BME-optimal phylogenies and the phylogeny returned by NJ unchanged, apart from the choice among ties. It nevertheless changes their multiplicative comparison.

The effect is already visible when *w*_*i*_ = *α/*2 for every *i*, so that *A*_*ij*_ = *α* off the diagonal. In this case

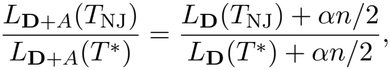

which converges to 1 as *α* grows even though neither phylogeny has changed. The star metric can also be absorbed into the pendant-edge weights of the fitted NJ phylogeny, so *ε*_NJ_(**D + A**) ≤ *ε*_NJ_(**D**). Under the uniform lifting above, all lower bounds considered in Section 2.4 satisfy LB(**D** + *A*) *≥ αn/*2, so the fit-based ratio certificate also converges to 1. Ratio certificates computed after such a lifting should not be interpreted as evidence that the original instance is easier or that NJ reconstructs a better phylogeny. Meaningful comparisons should use the original dissimilarities or a normalization that does not introduce this effect.

### 2.4 Lower bounds and computational cost

In this section, we present the hierarchy of lower bounds on *L*_**D**_(*T*\*) formed by the row-wise, quartet-based peeling, and *k*-based bounds, together with the complementary BMEP linear relaxation, and we compare their tightness and computational burden.

#### Row-wise bound

The row-wise lower bound is

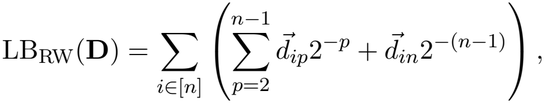

where 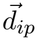 denotes the *p*-th smallest entry of the *i*-th row of **D**, so that 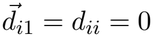.

The row-wise lower bound LB_RW_(**D**) introduced in [15] relaxes the BMEP requirement that the contributions of all rows arise from a common phylogeny. Instead, each row is minimized independently over the possible phylogenies. The resulting problem decomposes into *n* independent row-wise subproblems, whose optimal values sum to LB_RW_(**D**).

The row-wise minimum is attained by a caterpillar with taxon *i* at one end [15], for which the smallest dissimilarities are paired with the largest coefficients 2^*−p*^, while the largest dissimilarities are paired with the smallest coefficients.

#### Quartet-based peeling

Quartet-based peeling extracts from **D** a sequence of nonnegative components whose BME minima are certified by quartet consistency, and bounds the remaining residual by the row-wise bound. The procedure starts with the residual matrix *R* = **D** and an empty list of extracted components. At each round, NJ is run on the current residual *R* to obtain the first candidate phylogeny. Further candidates are generated by a random walk of *Nearest-Neighbor Interchanges (NNIs)* starting from this NJ phylogeny, occasionally restarted from an earlier candidate.

For each candidate *T*, we seek a dissimilarity matrix *C* = (*c*_*ij*_) such that 0 *≤ c*_*ij*_ *≤ R*_*ij*_ and quartet consistent with *T*. Each component retains all original taxa: extraction subtracts portions of the pairwise dissimilarities, leaving the residual *R − C*.

For four taxa, *ij* | *kl* denotes the resolution of the induced tree in which *i, j* and *k, l* form the two cherries. The component *C* is *quartet consistent* with *T* [10] if, for every quartet *ij* | *kl* displayed by *T*,

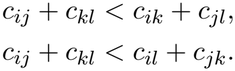

With *T* fixed, the component is sought through the following LP, whose variables are *c*_*ij*_ for *i < j*, extended by symmetry with *c*_*ii*_ = 0:

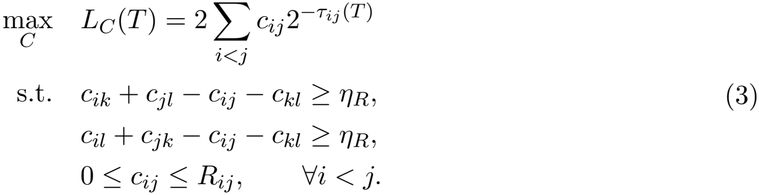

The first two constraint families are imposed for every quartet *ij* | *kl* displayed by *T*. Here *η*_*R*_ *>* 0 is a small prescribed margin on the differences between pair sums. With the default relative-margin setting, the requested margin is 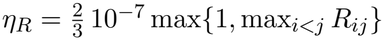. The maximum sets the scale of the margin; it does not impose a lower bound of 1 on either the margin or the individual entries of *C*. Since *T* is fixed, the objective is linear in *C*.

The entrywise bounds 0 *≤ c*_*ij*_ *≤ R*_*ij*_ remain mandatory, independently of the quartet margin. Consequently, every feasible component satisfies 0 *≤ C ≤ R ≤* **D**, and its extraction leaves a nonnegative residual *R − C*. If the positive quartet margin is incompatible with the available dissimilarities, no feasible component exists for that candidate; the entrywise bounds are never relaxed to satisfy the quartet constraints.

A component is retained for comparison only after verifying its bounds and all quartet inequalities. For each such verified component, the BME quartet-consistency theorem [12, Theorem 3.2.4] gives 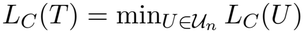. Thus the candidate *T* globally minimizes BME for the component constructed for it, even when *C* is not additive. Moreover, the BME coefficients are positive, so *C ≤R* implies *L*_*C*_(*U*) *≤L*_*R*_(*U*) for every phylogeny *U*. Taking minima shows that the certified component minimum cannot exceed the BME optimum of the current residual, or that of **D**. Maximizing *L*_*C*_(*T*) in the component LP therefore seeks the largest certifiable contribution within the available dissimilarities; it cannot produce an accepted component whose BME minimum exceeds the optimum of the matrix from which it is extracted.

Within the current round, we compare the verified pairs (*T, C*) using *L*_*C*_(*T*) +LB_RW_(*R− C*). The first term is the minimum of the component proposed for extraction, and the second is the row-wise lower bound on the remaining residual. The contributions of components accepted in earlier rounds are already fixed and are common to all candidates, so they do not affect this comparison.

We select the highest-scoring verified pair, provided its score exceeds LB_RW_(*R*) by more than 10^*−*12^. Only this pair is accepted in the current round. If *m* components have already been extracted, we store the selected component as *C*^(*m*+1)^, its phylogeny as *T*_*m*+1_, and update *R ← R − C*^(*m*+1)^. We then start a new round by running NJ again on this updated residual. Previously accepted components remain fixed. The procedure stops if no improving pair is found or a budget or component limit is reached.

Consequently, after *m* successful rounds, the extracted components are *C*^(1)^, …, *C*^(*m*)^, one from each round, and the final residual is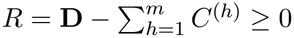. The final bound adds their certified minima and applies the row-wise bound once to this final residual:

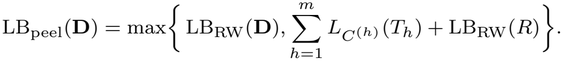

##### Peeling pseudocode

1. Set *R ←* **D** and *m ←* 0.
2. While the time and search budgets allow and the component limit is not reached:
  a. Run NJ on the current *R*; generate further candidates by the NNI walk starting from its output.
  b. For each fixed candidate *T*, seek a component *C* using (3). Retain the pair only after a complete check of all quartet inequalities and 0 *≤ C ≤ R*.
  c. Among the retained pairs, select the one with the largest *L*_*C*_ (*T*) + LB_RW_(*R −C*), provided this exceeds LB_RW_(*R*) by more than 10^*−*12^.
  d. If no improving pair is found, stop.
  e. Set *m ← m* + 1, store *C*^(*m*)^ *← C* and *T*_*m*_ *← T*, and update *R ← R − C*^(*m*)^.
  f. Repeat the round, running NJ on the updated residual.
3. Return LB_peel_(**D**), summing the minima of the stored components and adding the row-wise bound on the final residual.

###### Theorem 3.

*The peeling lower bound is valid and satisfies*

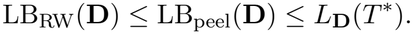

*Proof*. For every phylogeny *T ∈ U*_*n*_, the identity 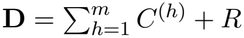 and linearity of the BME length in the dissimilarities give

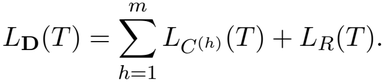

Each *T*_*h*_ minimizes the BME length for its component, so 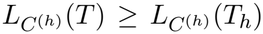 for every *h*. Moreover, *L*_*R*_(*T*) *≥* LB_RW_(*R*) by validity of the row-wise lower bound. Substituting these inequalities yields

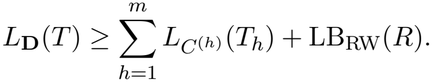

This holds in particular for *T* = *T*\*. Independently, LB_RW_(**D**) *≤ L*_**D**_(*T*\*). Both arguments of the maximum defining LB_peel_(**D**) are therefore lower bounds on *L*_**D**_(*T*\*), and so is their maximum. Finally, the same definition gives LB_peel_(**D**) *≥* LB_RW_(**D**), proving both inequalities. □

Theorem 3 makes the peeling certificate never weaker than the row-wise baseline. An accepted improving component makes the fit-based certificate strictly tighter when *ε*_NJ_ *>* 0. The choice of candidate topologies and the successive decomposition is heuristic; the minimum of every accepted component is certified, and the entire final residual is covered by the row-wise bound. Theorem 3 equally permits other component classes whose BME minima can be certified.

To solve (3), the implementation starts with sampled quartet constraints and adds the most violated inequalities in batches, up to the LP-row limit. A numerical buffer strengthens the LP constraints; the solution is clipped to [0, *R*_*ij*_] and checked against the requested positive margin without allowing violations. Every accepted component passes a complete scan of *all* quartets, including those absent from the current LP. An incomplete scan or a remaining violation rejects the component. A verified component remains usable even if its LP stops before maximizing *L*_*C*_(*T*): quartet consistency still certifies *T* as BME-optimal for the returned *C*.

A total wall-clock budget covers peeling, including a shared preparation and verification budget. Candidate time limits divide the remaining time across remaining candidate and component slots; component, candidate, and LP-row limits also bound the search. If no component is accepted, *R* = **D** and the method returns LB_RW_(**D**). If the procedure stops after successful rounds, all previously accepted components are retained and the row-wise bound is applied to their final residual.

#### *k*-based bound and comparison

Let *k*_*i*_ denote the number of off-diagonal zero entries in row *i* of **D**, let *k* = max{*k*_*i*_ : *i ∈* [*n*]}, and suppose that *k ≤ n−*2. Then 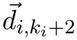 is the smallest positive entry in that row. Since *k*_*i*_ *≤n −* 2, every row contains at least one positive off-diagonal entry. Hence, every entry from position *k*_*i*_ + 2 onward is greater than or equal to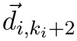. Therefore,

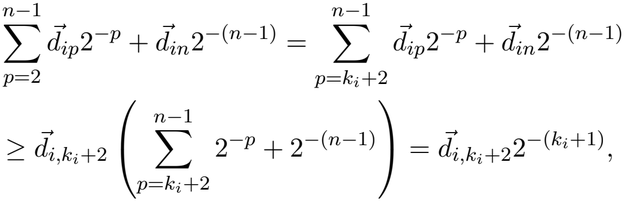

where the last equality follows from the finite geometric sum.

By denoting 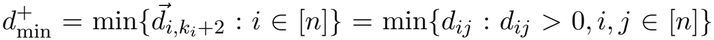, summing over all rows, we obtain

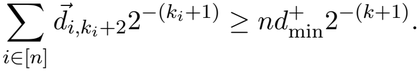

Hence, comparison of LB_RW_(**D**) with the preceding inequality allows us to state

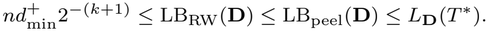

By Corollary 1 and Theorem 3, this gives

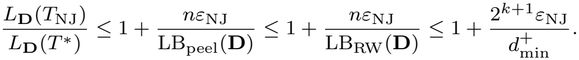

The same ordering holds for the direct ratios *L*_**D**_(*T*_NJ_)/ LB(**D**).

#### BMEP linear relaxation

The BMEP linear relaxation lower bound for *L*_**D**_(*T*\*) considered here uses the path-length, Kraft, and manifold conditions studied in [13]. For every pair *{i, j}* and every 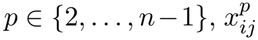 equals 1 if the path from *i* to *j* contains *p* edges and 0 otherwise.

We use 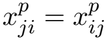. Relaxing integrality with 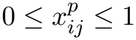 gives

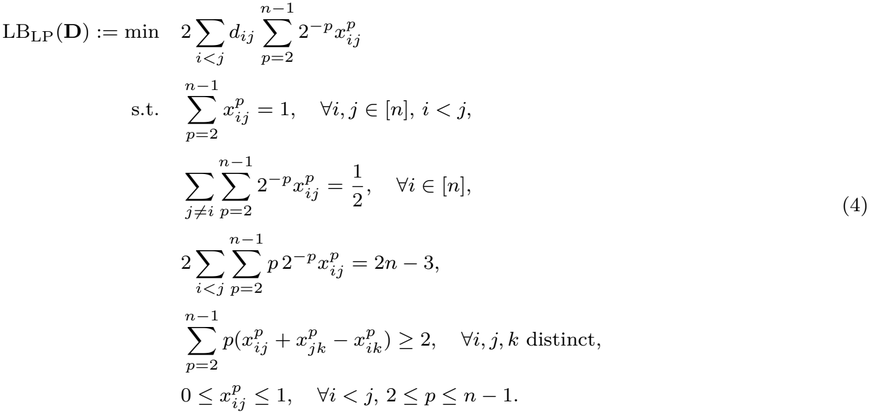

This relaxation gives an independent lower bound: no general ordering relative to the other bounds of this section is asserted.

#### Computational complexity

Computing LB_LP_(**D**) requires solving (4), an LP with 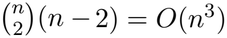 variables and *O*(*n*^3^) constraints, which in practice is much more expensive than the fitting LP (1), with 2*n* −2 variables and *O*(*n*^2^) constraints.

Computing LB_RW_(**D**) requires sorting the off-diagonal entries of each row, which takes *O*(*n*^2^ log *n*) time overall.

Peeling (Section 2.4) uses *O*(*n*^2^) variables per candidate LP and up to 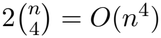 quartet inequalities. Each full verification scan takes *O*(*n*^4^) time; row generation may require repeated scans. Its total effort includes NJ candidate generation, NNI moves, candidate LPs, verification, and row-wise evaluations of candidate residuals taking *O*(*n*^2^ log *n*) each; it depends on the component and candidate budgets and separation rounds. The implementation uses simplex, with no polynomial worst-case guarantee. At a time limit, verified components are retained or the row-wise fallback is returned. The broader successful size range in our tests does not establish better worst-case complexity or dominance over LB_LP_(**D**).

For dense input, the *k*-based bound takes Θ(*n*^2^) sequential time: one scan determines *k* and 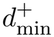, matching the input-reading cost.

## 3. Numerical experiments

### Experimental setting

We evaluated the certificates on nine biological dissimilarity matrices, ranging from 12 to 500 taxa. For each instance, we ran NJ, solved the fitting LP (1) to obtain *ε*_NJ_, computed the row-wise and *k*-based certificates, and applied the peeling heuristic. The BMEP linear relaxation (4) was run with a time limit of 3600 seconds per instance. To further assess the scalability of peeling, we also tested a randomly selected 100-taxon submatrix of SeedPlants500, denoted by SeedPlants100 in Table 1.

**Table 1:** Upper bounds on *L*_**D**_(*T*_NJ_)*/L*_**D**_(*T*\*) and peeling cost. For each lower bound, gap is *L*_**D**_(*T*_NJ_)/ LB(**D**) and fit is 1 +*nε*_NJ_/ LB(**D**). Trials/components gives candidate LPs tested and verified components accepted; time includes candidate generation, component LPs, and quartet verification, excluding NJ fitting and the BMEP linear relaxation. Times report actual elapsed peeling time, subject to a global limit of 3600 seconds. Superscript *v* indicates exhaustion of the shared 300-second preparation and quartet-verification budget; superscript *c* indicates candidate timeouts. Each candidate receives a share of the remaining global time, reserving time for later candidates and component rounds. Peeling stops when a round accepts no component, even if global time remains. Neither marked run accepted a component, so both return the row-wise bound. Entries marked n.a. denote LP runs not completed within 3600 seconds or *k*-based ratios above 1000. Bold values mark the smallest reported gap and fit certificates per instance, including ties. SeedPlants100 is a random subset of SeedPlants500.

|  |  |  | Range | LP relaxation |  | Peeling |  | Row-wise |  | *k*-based |  | Peeling cost |  |
| Instance | *n* | *ε*<sub>NJ</sub>×10<sup>3</sup> | *d*<sub>max</sub>/*d*<sub>min</sub> | gap | fit | gap | fit | gap | fit | gap | fit | Trials/comp. | Time (s) |
|---|---|---|---|---|---|---|---|---|---|---|---|---|---|
| Primates12 | 12 | 7.740 | 117.16 | 1.021 | 1.484 | **1.002** | **1.475** | 1.288 | 1.610 | 46.711 | 23.143 | 8/1 | 11.7 |
| M17 | 17 | 3.389 | 9.74 | **1.012** | **1.367** | 1.024 | 1.372 | 1.224 | 1.445 | 3.633 | 2.320 | 8/1 | 12.7 |
| M18 | 18 | 12.129 | 37.01 | **1.028** | **1.890** | 1.072 | 1.928 | 1.247 | 2.080 | 11.802 | 11.223 | 8/1 | 14.4 |
| SeedPlants500 | 500 | 89.879 | 3.01×10<sup>15</sup> | n.a. | n.a. | **1.409** | **26.915** | **1.409** | **26.915** | n.a. | n.a. | 2/0 | 302.0<sup>*v*</sup> |
| M43 | 43 | 6.013 | 65.89 | **1.047** | **1.768** | 1.052 | 1.772 | 1.205 | 1.884 | 24.486 | 18.956 | 8/1 | 30.8 |
| M62 | 62 | 8.356 | 48.42 | n.a. | n.a. | **1.038** | **1.789** | 1.209 | 1.919 | 12.712 | 10.658 | 8/1 | 125.7 |
| RbcL55 | 55 | 15.537 | 16.36 | **1.068** | **2.816** | 1.078 | 2.832 | 1.265 | 3.151 | 3.828 | 7.508 | 16/1 | 116.6 |
| Rana64 | 64 | 4.959 | 7.55×10<sup>14</sup> | n.a. | n.a. | **1.083** | **2.419** | 1.349 | 2.768 | n.a. | n.a. | 16/1 | 200.8 |
| M82 | 82 | 12.289 | 243.75 | n.a. | n.a. | **1.148** | **4.514** | 1.437 | 5.399 | 26.594 | 82.422 | 8/1 | 1639.7 |
| SeedPlants100 | 100 | 47.194 | 320.93 | n.a. | n.a. | **1.344** | **10.887** | **1.344** | **10.887** | 29.043 | 214.621 | 4/0 | 1797.4<sup>*c*</sup> |

The experiments were performed on a platform with 20 AMD EPYC 7413 cores at 2.65 GHz, 200 GB of RAM, 300 GB of local storage, and 30 TB of NAS storage for home directories, running Ubuntu 24.04 LTS. For peeling, we used HiGHS 1.15.1 with four LP threads, one quartet-verification worker, and random seed 42. Table 1 also reports the number of candidate LPs tested, accepted components, and elapsed peeling time for each instance.

The BMEP linear relaxation was completed within the time limit on five instances, the largest having 55 taxa. On larger instances, it did not complete within 3600 seconds; these runs are marked by n.a. in the LP columns of Table 1. All computations excluding peeling and the BMEP linear relaxation, including the fitting LP (1), required less than five minutes per instance. Peeling timings are reported separately and do not include the BMEP linear relaxation.

For comparison, for any dissimilarity matrix **D**, let *d*_max_ := max_*i<j*_ *d*_*ij*_ and recall that *d*_min_ = min_*i<j*_ *d*_*ij*_ (Section 2.3). If *d*_min_ *>* 0, Kraft’s equality gives, for every *T ∈ U*_*n*_,

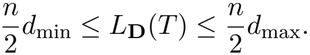

Consequently, the ratio between the BME values of any two phylogenies is at most *d*_max_*/d*_min_. We report this quantity only as a range-based baseline, not as one of our certificates.

For each available lower bound, Table 1 reports the direct and fit-based ratio certificates defined in Section 2.1 as “gap” and “fit”, respectively.

### Comparison of the certificates

Whenever it is available, the BMEP linear relaxation ratio certificate improves on the row-wise and *k*-based certificates. For the BMEP linear relaxation, peeling, and row-wise denominators, the direct ratio certificate is smaller on all reported instances; for the coarser *k*-based ratio certificate, the fit-based certificate is sometimes smaller.

### Peeling certificates and running times

Peeling improves on the row-wise and *k*-based certificates on eight of the nine biological matrices. On Primates12, the direct ratio decreases from 1.288 to 1.002 and the fit-based certificate from 1.610 to 1.475; on M82, the corresponding changes are from 1.437 to 1.148 and from 5.399 to 4.514. SeedPlants500 returns the row-wise fallback.

Peeling is complementary to the BMEP linear relaxation: its Primates12 lower bound is larger (0.195572 versus 0.191886), whereas the BMEP linear relaxation is stronger on M17, M18, M43, and RbcL55. When both bounds are available, their maximum can be used as LB(**D**).

Peeling takes 11.7 seconds on Primates12 and 1639.7 seconds (27.3 minutes) on M82. The seven successful runs with at most 64 taxa each take less than five minutes and retain one verified component, as does M82. Strengthened bounds on M62, Rana64, and M82 extend the successful tested range from 55 taxa for the BMEP linear relaxation to 82 taxa for peeling.

On SeedPlants100, four candidate LPs produce no accepted component before their time limits; the total peeling time is 1797.4 seconds. SeedPlants500 reaches its verification limit after 302.0 seconds without a completed quartet scan. Both return the valid row-wise bound. Practical size limits depend on the instance, candidate choices, and budgets rather than fixed thresholds at 55, 82, or 100 taxa.

### Sensitivity of the *k*-based certificate to small entries

The *k*-based certificate is much more sensitive than the row-wise certificate to small positive entries relative to the fitting error.

A small value of *k* controls only the exponential factor 2^*k*+1^; it does not control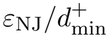. Thus, even when *k* = 0, a very small positive entry can produce a weak bound, as for Primates12 and M82. SeedPlants500 and Rana64 contain strictly positive entries of machine-precision magnitude: their smallest off-diagonal entries are 8.32667 *×*10^*−*17^ and 5.55112 *×*10^*−*17^, respectively.

Their raw *k*-based certificates exceed 1000 and are suppressed in the table. All ten tested matrices have *k* = 0 when zeros are counted exactly. We retain the original positive entries in computing *k* and 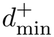; replacing them by zero would change the instance. Their range baselines are therefore very large but finite, as reported in Table 1.

## 4 Conclusions

Since its introduction, NJ has been extensively studied for its computational efficiency and its ability to recover accurate phylogenetic topologies. Its modern interpretation as a greedy heuristic for the BMEP raises a complementary question: how close is the phylogeny actually returned by NJ to the BME optimum on a given dissimilarity matrix? In this article, we have shown how this question can be addressed through computable, instance-specific certificates of its approximation ratio, without requiring an optimal solution of the BMEP.

Our approach provides two complementary types of certificates. The first, the direct ratio certificate, compares the BME length of the NJ phylogeny with a certified lower bound on the BME optimum. To obtain informative certificates at different computational costs, we developed a hierarchy of lower bounds, comprising the *k*-based, row-wise, and quartet-based peeling bounds. These satisfy

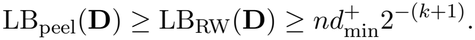

The BMEP linear relaxation provides an additional, complementary lower bound whose relative strength depends on the instance.

The second, the fit-based ratio certificate, rests on a new connection between BME suboptimality and additive tree fitting. We proved that the BME length of any phylogeny *T* exceeds the optimum by at most *nε*_*T*_, where *ε*_*T*_ is its additive fitting error. For the NJ phylogeny, this yields 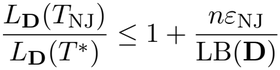, for any positive lower bound LB(**D**) on the BME optimum. We also derived a sufficient condition for the exact BME optimality of the NJ phylogeny, based on its additive fitting error and the fitted internal edge weights.

Our numerical experiments demonstrate that informative certificates can be obtained on biological datasets without solving the BMEP. On nine benchmark datasets with 12 to 500 taxa, the row-wise bound alone certifies that the BME length of the NJ phylogeny exceeds the optimum by at most 43.7%. The proposed quartet-based peeling bound improves on the row-wise bound on eight of the nine datasets, with successful instances containing up to 82 taxa. Using the strongest available lower bound for each dataset, we obtain certified approximation ratios between 1.002 and 1.409. These results also illustrate the trade-off between computational effort and certificate strength: the inexpensive row-wise bound provides a baseline certificate, while peeling and the BMEP linear relaxation can yield substantially stronger bounds at higher computational cost.

The certificates quantify approximation quality with respect to the BME objective and should not be confused with guarantees of correct phylogenetic topology. Moreover, as shown by our analysis of additive liftings, multiplicative certificates can be sensitive to transformations of the dissimilarity matrix that leave the reconstructed and optimal phylogenies unchanged. Their interpretation, therefore, requires attention to the scale and structure of the input data.

Although our analysis focuses on NJ, the proposed framework applies to any heuristic for the BMEP, as it only requires the BME length of the returned phylogeny and, for the fit-based certificate, its additive fitting error. More generally, our results complement the traditional assessment of phylogenetic methods by providing a quantitative measure of their performance relative to a well-defined optimization criterion. They show that the BME quality of a reconstructed phylogeny can be certified on the very instance from which it was obtained.

## Acknowledgements

DC acknowledges support from the Belgian National Fund for Scientific Research (FNRS) via the grant FNRS PDR 40007831 and the Fondation Louvain, via the grant “COALESCENS”. FP acknowledges funding from the European Union under the Horizon Europe Marie Skłodowska-Curie Actions, project OPTItree (grant agreement No. 101272250). Views and opinions expressed are, however, those of the authors only and do not necessarily reflect those of the European Union or the European Research Executive Agency. Neither the European Union nor the granting authority can be held responsible for them. ChatGPT (OpenAI) and Claude (Anthropic) were used to draft and revise parts of the manuscript, and ChatGPT to generate the code. The authors reviewed all outputs and take full responsibility for the work.

